# Strong long-range connections mark earlier cortical responses beyond surface geometry in humans

**DOI:** 10.64898/2026.12.25.776788

**Authors:** Zekai Yu, the Alzheimer’s Disease Neuroimaging Initiative

**Affiliations:** School of Computer Science and Technology, Hangzhou Dianzi University, Hangzhou, Zhejiang Province 310018, PR China

**Keywords:** Cortical stimulation, evoked potentials, structural connectivity, cortical geometry, response latency, TMS–EEG

## Abstract

How much earlier does a strongly connected cortical target respond beyond both three-dimensional and cortical surface distance? We aligned a human intracranial stimulation atlas with independent tractography. Across 3,984 directed pairs separated by 50–110 mm, responses began 3.60 ms earlier at strongly connected targets after adjustment for separation, hemisphere, and sampling coverage. Joint adjustment for Euclidean and cortical surface distances preserved a 3.25 ms difference. Across distance bands, the largest estimated difference was 4.95 ms at 65–80 mm. This timing advantage persisted after adjusting for evoked amplitude and replicated in peak latency and modeled axonal conduction delay. Structural weights improved held-out response-probability predictions at 202 of 317 sites, while whole latency profiles changed little. At shared distant electrodes in a separate TMS–EEG study, right prefrontal stimulation elicited larger responses than left motor stimulation (17/20 participants at 25–75 ms; 20/20 at 75–150 ms).

## INTRODUCTION

Two cortical targets lie equally far from a stimulating electrode. One responds first. What feature of the brain’s anatomy predicts the difference in onset? The folded cortical sheet and the long-range fibers that connect its regions provide two routes for activity to reach a distant target. ^1–3^ A difference of several milliseconds between routes could change the order in which inputs reach that target.

The geometry of the cortical sheet constrains the spatial patterns available to neural activity.^4–6^ Network models describe how projections between areas support communication across that sheet. ^7–11^ Both accounts predict strong local responses. Structural weights decline with separation, ^12–14^ and points across a sulcus may be close in three dimensions but far apart along the surface. ^15^ Estimating the contribution of structural connectivity therefore requires comparisons that account for both forms of distance.

The spatial pattern of an evoked response and the time at which it begins provide two distinct tests of these anatomical constraints. Functional MRI maps spatial correlations across the cortex. ^16–18^ Single-pulse direct electrical stimulation coupled with stereoelectroencephalography (SEEG) provides a common time origin for measuring cortico-cortical evoked potentials (CCEPs) at millisecond resolution. ^19–23^ Large-scale CCEP atlases and clinical stimulation studies have linked the spatial distribution and timing of evoked responses to distance and structural connectivity.^24–30^ Recent neural-field modeling predicts that non-local projections should influence evoked activity particularly strongly on short timescales. ^31^

Here we align the F-TRACT stimulation atlas with Human Connectome Project (HCP) tractography. We estimate the timing contrast between strong connections and other pairs at comparable distances and ask whether it survives adjustment for the shortest path along the folded cortex. We then predict responses at unseen stimulation sites. This second test separates a shift in onset at selected targets from a change in the full map of responding regions. A separate stimulation study assesses the spatial distribution of early scalp voltages within individuals.

## RESULTS

### Strongly connected targets respond earlier at comparable distances

We quantified CCEP onset latencies across 3,984 directed cortical region pairs separated by 50– 110 mm in the older F-TRACT age stratum (ages_15_100, Glasser-360 parcellation). ^2,25^ Among these directed pairs, 230 were linked by strong long-range white-matter pathways (top 40% of nonzero long-range HCP structural connections) and 3,754 had lower or zero tractography weights. Median onset latency was 29.2 ms for strongly connected pairs and 34.0 ms for the reference group (Figure 1b).

**Figure 1.**
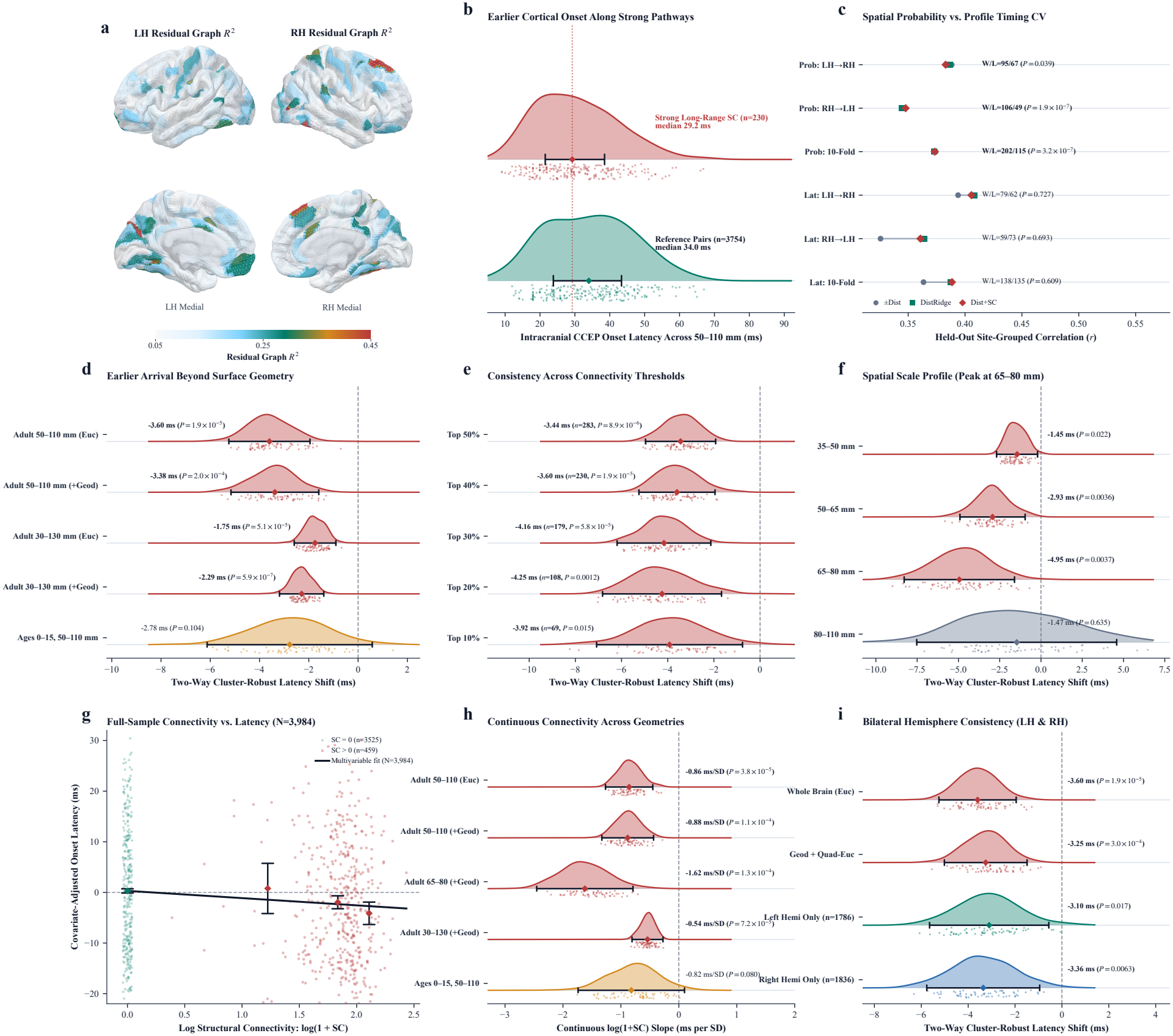
Long-range structural connectivity and cortical response timing. **a**, Regional fraction of residual response-probability variance fitted by long-range graph modes after bilateral surface projection. **b**, Observed onset distributions at 50–110 mm. Dotted lines mark medians and points show a display sample. **c**, Held-out correlations for response probability and onset latency. W/L gives counts of sites with higher and lower correlations after adding structural weight to distance ridge. **d–f**, Adjusted differences by distance model, strength threshold and distance band. **g**, Centered latency after covariate adjustment. The line uses all 3,984 pairs. Points display 320 of 3,525 zero weights with horizontal jitter and all 459 positive weights within the plotting limits. Binned means carry descriptive 95% intervals. **h**, Continuous slopes per within-sample standard deviation (SD). **i**, Bilateral and hemisphere-specific estimates. In **d–f, h, i**, distributions depict 300 stimulation-region bootstrap fits per model. Diamonds and bars denote coefficients and two-way cluster-robust 95% confidence intervals (CIs).

After adjustment for Euclidean distance, its quadratic term, interhemispheric status and sampling coverage, responses at strongly connected pairs began 3.60 ms earlier (95% confidence interval [CI] 1.95–5.25 ms, two-way cluster-robust *P* = 1.86 *×* 10*^−^*^5^, Figure 1d and Table 1). Extending the analysis to 30–130 mm yielded an estimated difference of 1.75 ms across 10,601 directed pairs, including 915 strong connections (*P* = 5.1 *×* 10*^−^*^5^).

**Table 1.**
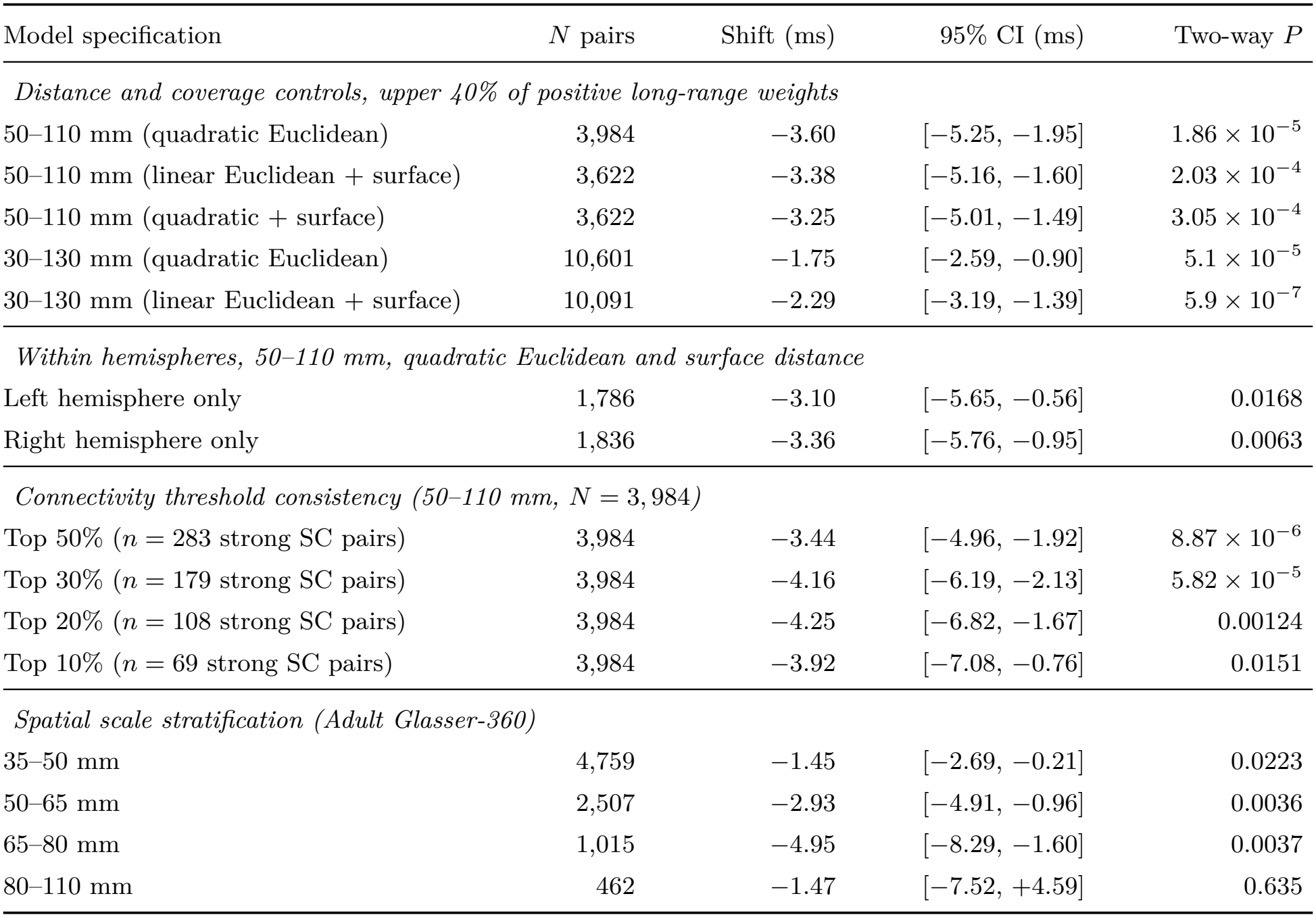
Adjusted onset latency for strongly connected versus reference pairs. A negative coefficient indicates earlier onset in the strong group.

| Model specification | *N* pairs | Shift (ms) | 95% CI (ms) | Two-way *P* |
|---|---|---|---|---|
| *Distance and coverage controls, upper 40% of positive long-range weights* |  |  |  |  |
| 50–110 mm (quadratic Euclidean) | 3,984 | −3.60 | [−5.25, −1.95] | 1.86 × 10<sup>−5</sup> |
| 50–110 mm (linear Euclidean + surface) | 3,622 | −3.38 | [−5.16, −1.60] | 2.03 × 10<sup>−4</sup> |
| 50–110 mm (quadratic + surface) | 3,622 | −3.25 | [−5.01, −1.49] | 3.05 × 10<sup>−4</sup> |
| 30–130 mm (quadratic Euclidean) | 10,601 | −1.75 | [−2.59, −0.90] | 5.1 × 10<sup>−5</sup> |
| 30–130 mm (linear Euclidean + surface) | 10,091 | −2.29 | [−3.19, −1.39] | 5.9 × 10<sup>−7</sup> |
| *Within hemispheres, 50–110 mm, quadratic Euclidean and surface distance* |  |  |  |  |
| Left hemisphere only | 1,786 | −3.10 | [−5.65, −0.56] | 0.0168 |
| Right hemisphere only | 1,836 | −3.36 | [−5.76, −0.95] | 0.0063 |
| *Connectivity threshold consistency (50–110 mm, N* = 3, 984*)* |  |  |  |  |
| Top 50% (*n* = 283 strong SC pairs) | 3,984 | −3.44 | [−4.96, −1.92] | 8.87 × 10<sup>−6</sup> |
| Top 30% (*n* = 179 strong SC pairs) | 3,984 | −4.16 | [−6.19, −2.13] | 5.82 × 10<sup>−5</sup> |
| Top 20% (*n* = 108 strong SC pairs) | 3,984 | −4.25 | [−6.82, −1.67] | 0.00124 |
| Top 10% (*n* = 69 strong SC pairs) | 3,984 | −3.92 | [−7.08, −0.76] | 0.0151 |
| *Spatial scale stratification (Adult Glasser-360)* |  |  |  |  |
| 35–50 mm | 4,759 | −1.45 | [−2.69, −0.21] | 0.0223 |
| 50–65 mm | 2,507 | −2.93 | [−4.91, −0.96] | 0.0036 |
| 65–80 mm | 1,015 | −4.95 | [−8.29, −1.60] | 0.0037 |
| 80–110 mm | 462 | −1.47 | [−7.52, +4.59] | 0.635 |

Within hemispheres, adding cortical surface distance to a model with linear Euclidean distance and sampling coverage gave a 3.38 ms earlier onset across 50–110 mm (3,622 pairs, 95% CI 1.60– 5.16 ms, *P* = 2.03 *×* 10*^−^*^4^) and a 2.29 ms earlier onset across 30–130 mm (10,091 pairs, 95% CI 1.39–3.19 ms, *P* = 5.9 *×* 10*^−^*^7^). Simultaneously adjusting for surface distance and quadratic Euclidean distance gave a 3.25 ms difference at 50–110 mm (95% CI 1.49–5.01 ms, *P* = 3.05*×*10*^−^*^4^, Figure 1i).

Modelling continuous log-transformed structural connectivity (SC) across all 3,984 directed pairs gave a 0.86 ms earlier onset per standard deviation (SD) increase in log(1 + SC) (95% CI 0.45– 1.27 ms, *P* = 3.79 *×* 10*^−^*^5^, Figure 1g, h). The surface-adjusted slopes were *−*0.88 ms per SD across 50–110 mm (*P* = 1.1 *×* 10*^−^*^4^) and *−*0.54 ms per SD across 30–130 mm (*P* = 7.2 *×* 10*^−^*^5^).

### The largest estimated onset difference occurs at 65–80 mm

Across four contiguous distance bands, the largest adjusted estimate occurred at 65–80 mm. Among 1,015 pairs in this band, 54 met the strong-connection criterion. Their estimated onset was 4.95 ms earlier (95% CI 1.60–8.29 ms, *P* = 0.0037). The continuous slope was *−*1.62 ms per SD after surface adjustment (*P* = 1.3 *×* 10*^−^*^4^, Figure 1f, h). At 35–50 mm and 50–65 mm, the corresponding binary contrasts were *−*1.45 and *−*2.93 ms. At 80–110 mm, 20 strong pairs contributed to an estimate of *−*1.47 ms (95% CI *−*7.52 to 4.59 ms). Table S1 gives the continuous slopes for each band.

Varying the structural threshold from the upper 50% to the upper 10% of positive long-range weights gave a 3.44–4.25 ms earlier onset across all five definitions (Figure 1e and Table S2). With quadratic Euclidean distance, surface distance and coverage in the same model, the contrast was *−*3.10 ms in the left hemisphere (1,786 pairs, *P* = 0.0168) and *−*3.36 ms in the right (1,836 pairs, *P* = 0.0063, Figure 1i).

Because larger evoked responses can cross a fixed detection threshold earlier, we conducted four complementary sensitivity analyses (Table S10). Adding log-transformed evoked amplitude to the primary model left a *−*3.35 ms onset shift (95% CI *−*5.00 to *−*1.71 ms, *P* = 6.28 *×* 10*^−^*^5^), and jointly controlling for amplitude and rising slope left *−*2.98 ms (*P* = 1.57 *×* 10*^−^*^4^). Under simultaneous Euclidean, quadratic Euclidean, surface-distance and amplitude adjustment within hemispheres, the onset shift remained *−*2.68 ms (*P* = 2.07 *×* 10*^−^*^3^); in the 65–80 mm band, adding log-amplitude to the primary model gave *−*4.91 ms (*P* = 4.15 *×* 10*^−^*^3^). Peak latency showed an even larger advantage (*−*3.79 ms primary, *P* = 8.09 *×* 10*^−^*^5^; *−*3.01 ms after dual-geometry and amplitude control, *P* = 3.56 *×* 10*^−^*^3^), and dynamical-causal-modeling axonal conduction delay likewise shortened (*−*2.40 ms primary, *P* = 2.66 *×* 10*^−^*^4^; *−*1.86 ms after dual-geometry control, *P* = 3.64 *×* 10*^−^*^3^). Finally, optimal 1:1 distance matching paired all 230 strong connections with reference pairs separated by a median Euclidean difference of 0.007 mm and confirmed earlier onset (median 29.25 versus 33.67 ms, mean Δ = *−*3.29 ms, Wilcoxon *P* = 2.69 *×* 10*^−^*^3^; dual-geometry intra-hemispheric matching, *N* = 195 pairs, mean Δ = *−*2.81 ms, *P* = 5.53 *×* 10*^−^*^3^).

### Structural weights improve the prediction of response probability

Bilateral geometric eigenmodes captured a median fraction of response-probability variance of 0.504 for left-hemisphere sources and 0.485 for right-hemisphere sources, while long-range graph modes captured regional variation in the remaining variance across association cortex (Figure 1a). To test whether structural connectivity improves out-of-sample generalization to unseen stimulation sites, we compared models with and without structural weight across ten source-grouped folds (Figure 1c). For response probability, the distance ridge model yielded a median held-out correlation of 0.373. Adding SC improved this correlation at 202 of 317 stimulation regions (63.7%, paired median Δ*r* = +0.0028, *P* = 3.19 *×* 10*^−^*^7^). Across hemispheres, 95 of 162 right-hemisphere and 106 of 155 left-hemisphere test sources showed positive changes (Table 2 and Table S3).

**Table 2.** Held-out response profiles and paired TMS–EEG amplitudes. For prediction, counts give sites with higher correlation after adding SC. For scalp recordings, values are medians across participants; all tests are two-sided.

| Endpoint | *N* | Reference | Comparison | *P* |
|---|---|---|---|---|
| *Intracranial CCEP site-grouped CV (DistRidge vs. Dist+SC)* |  |  |  |  |
| Probability, 10-fold CV | 317 | *r* = 0.373 | 202/317 | 3.19 × 10<sup>−7</sup> |
| Probability, LH→RH | 162 | *r* = 0.387 | 95/162 | 0.0395 |
| Probability, RH→LH | 155 | *r* = 0.344 | 106/155 | 1.91 × 10<sup>−7</sup> |
| Latency, 10-fold CV | 273 | *r* = 0.387 | 138/273 | 0.609 |
| *TMS–EEG, active minus sham, right DLPFC (F4) vs. left M1 (C3)* |  |  |  |  |
| Shared distant RMS (25–75 ms, 7 ch) | 20 | M1 2.38 *μ*V | DLPFC 5.62 *μ*V (17/20) | 8.2 × 10<sup>−5</sup> |
| Shared distant RMS (75–150 ms, 7 ch) | 20 | M1 2.06 *μ*V | DLPFC 5.41 *μ*V (20/20) | 1.91 × 10<sup>−6</sup> |
| Shared distant RMS (150–240 ms, 7 ch) | 20 | M1 1.80 *μ*V | DLPFC 3.33 *μ*V (18/20) | 1.34 × 10<sup>−4</sup> |
| Shared distant beta RMS (25–75 ms) | 20 | M1 1.14 *μ*V | DLPFC 3.90 *μ*V (20/20) | 1.91 × 10<sup>−6</sup> |
| Contralateral hemisphere RMS (25–75 ms) | 20 | M1 (RH) 2.36 *μ*V | DLPFC (LH) 7.46 *μ*V (17/20) | 8.2 × 10<sup>−5</sup> |

For onset latency, the median held-out correlation was 0.387 for distance ridge and 0.388 with structural weight. The paired change was positive at 138 of 273 sites (*P* = 0.609). These correlations summarize whole target profiles, whereas the 3.60 ms contrast measures a conditional mean shift for the 230 strong pairs among the 3,984 eligible pairs.

### Distant scalp responses differ within individuals

Scalp recordings allow us to hold the participant and recording electrodes constant while changing the stimulation site. We analyzed transcranial magnetic stimulation with electroencephalography (TMS–EEG) in 20 participants. Of 7,907 retained epochs, 5,912 followed active stimulation. We subtracted sham waveforms from active waveforms separately for right dorsolateral prefrontal cortex (DLPFC, F4) and left primary motor cortex (M1, C3) stimulation (Figure 2a–c). ^32–34^

**Figure 2.**
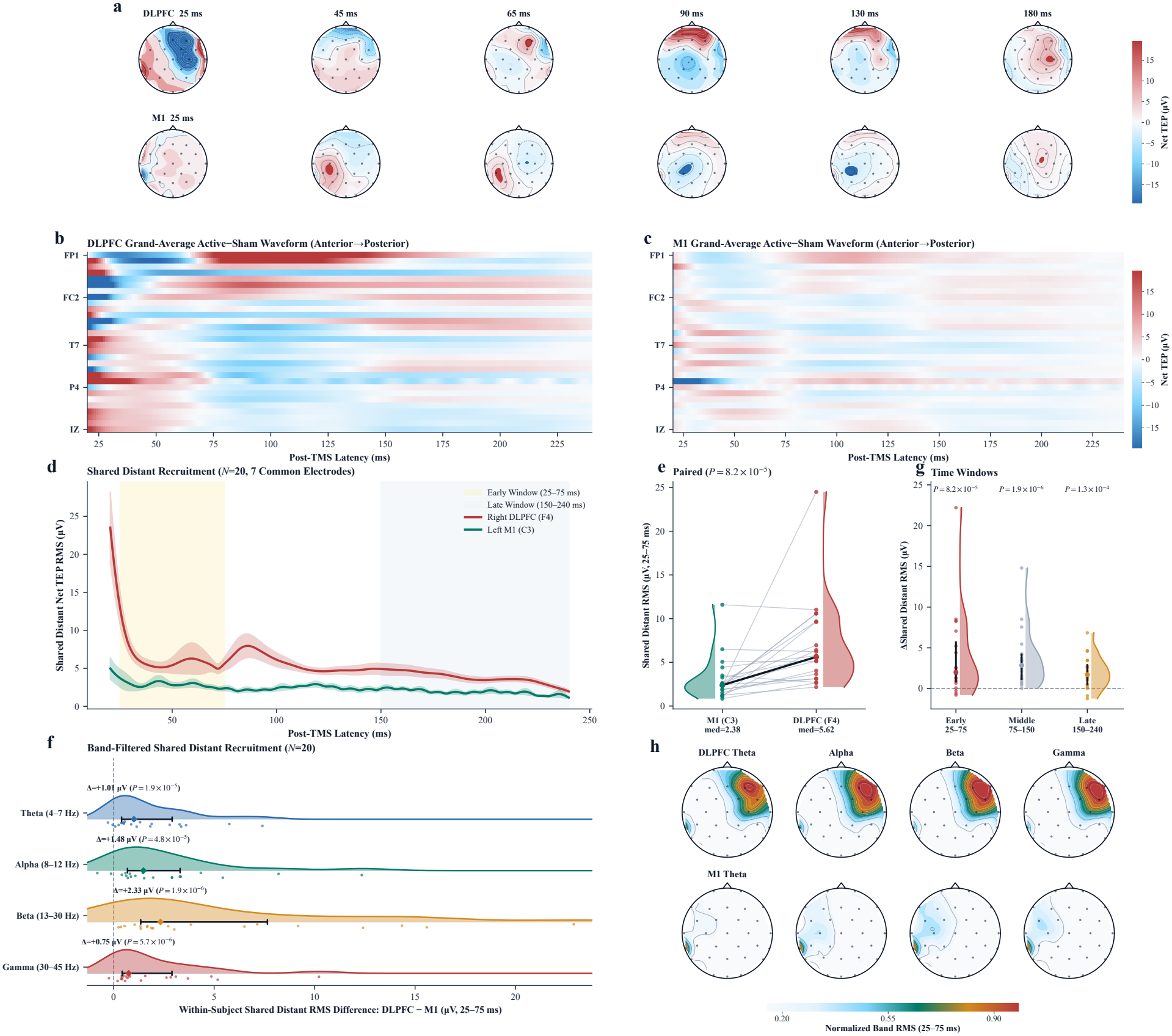
Distant scalp responses to right prefrontal and left motor stimulation. **a,** Grand-average active-minus-sham potentials at six latencies after right DLPFC (F4, upper row) and left M1 (C3, lower row) stimulation. **b, c**, Corresponding potentials across channels ordered from anterior to posterior. **d**, Mean instantaneous root mean square (RMS) amplitude across the seven shared distant electrodes (*d >* 0.85 from both F4 and C3: P4, O1, O2, P8, IZ, CP6 and TP10) with standard error shading. The 5,912 active epochs contribute to a total of 7,907 epochs including sham. **e**, Paired shared distant RMS over 25–75 ms. Lines join measurements from the same participant. **f**, Within-participant DLPFC-minus-M1 shared distant RMS differences after band filtering (25–75 ms). Markers and bars show medians and quartiles. **g**, Paired shared distant RMS differences in the early, middle and late windows. **h**, Band-filtered channel RMS normalized to the maximum in each map. Comparisons are at the sensor level. Displayed *P* values are nominal two-sided signed-rank tests across 20 participants.

To avoid site-specific electrode asymmetry, we evaluated both stimulation conditions on the exact same seven distant posterior electrodes separated by *d >* 0.85 from both F4 and C3 (P4, O1, O2, P8, IZ, CP6 and TP10). In the 25–75 ms window, shared distant root mean square (RMS) amplitude was higher after right DLPFC stimulation than after left M1 stimulation in 17 of 20 participants (medians 5.62 versus 2.38 *µ*V, paired two-sided *P* = 8.2 *×* 10*^−^*^5^, Figure 2d, e and Table 2). This advantage persisted across the 75–150 ms window in all 20 participants (5.41 versus 2.06 *µ*V, *P* = 1.91 *×* 10*^−^*^6^) and the 150–240 ms window in 18 of 20 participants (3.33 versus 1.80 *µ*V, *P* = 1.34 *×* 10*^−^*^4^, Figure 2g).

Across all four filter bands in the 25–75 ms window, shared distant RMS was consistently higher after right DLPFC than left M1 stimulation: theta (1.57 versus 0.47 *µ*V, 18/20, *P* = 1.9 *×* 10*^−^*^5^), alpha (2.36 versus 0.71 *µ*V, 18/20, *P* = 4.8 *×* 10*^−^*^5^), beta (3.90 versus 1.14 *µ*V, 20/20, *P* = 1.91 *×* 10*^−^*^6^), and gamma (1.52 versus 0.36 *µ*V, 19/20, *P* = 5.7 *×* 10*^−^*^6^, Figure 2f, h and Table S4).

### Anatomical coupling helps rank stimulation sites for a common target

Which stimulation sites most often elicit a response at a given cortical target? We ranked sites using a model that combines a local distance kernel with long-range structural connectivity at fixed weights of 0.70 and 0.30. The resulting map identified how the ranking of cortical sites changed when we added long-range connections to the model of engagement of four left cingulate regions (Figure 3a).

**Figure 3.**
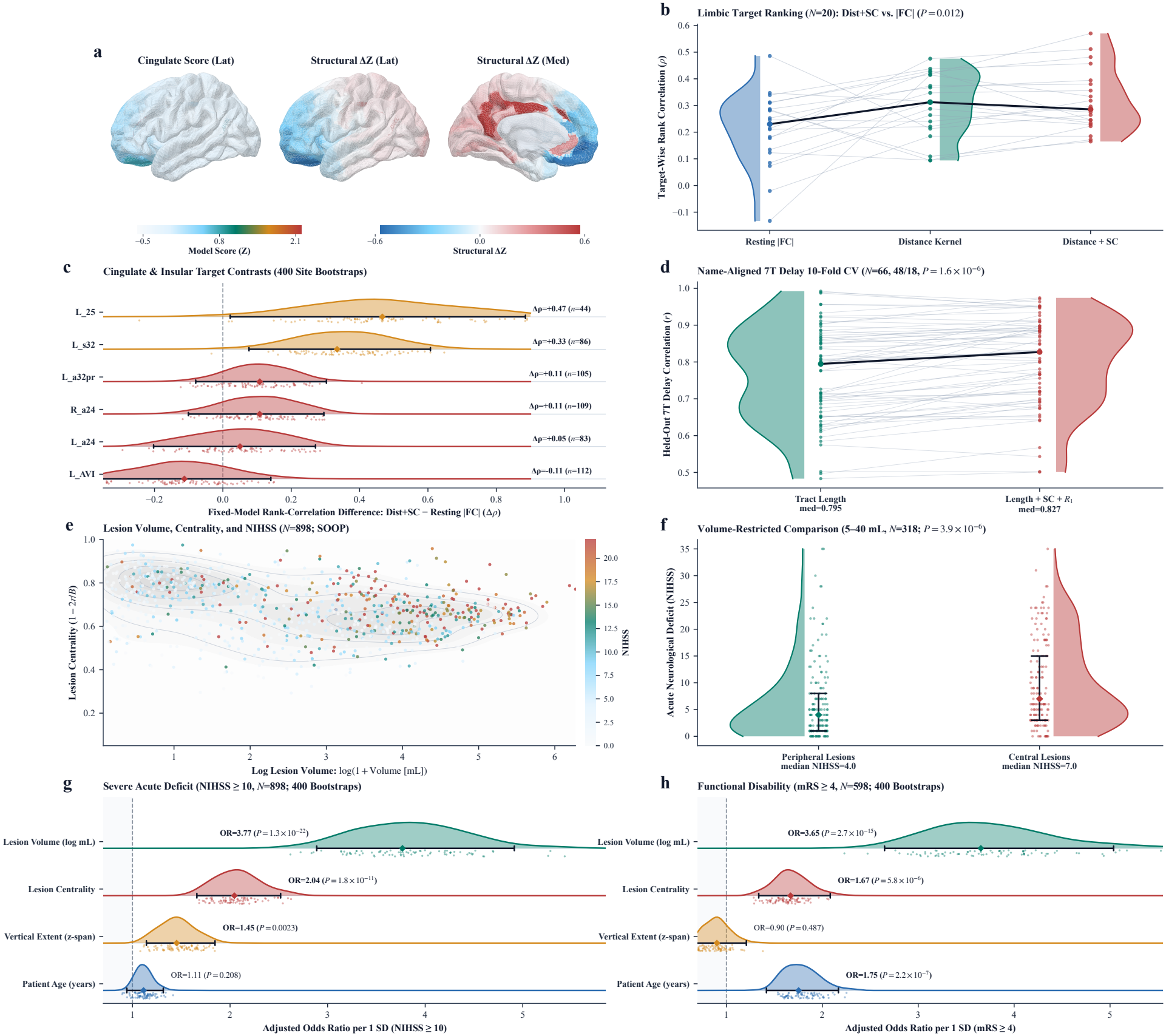
Anatomical models of target engagement, 7 T delay consistency and lesion position. **a**, Mean model score for four left cingulate targets and standardized score change (Δ*Z*) from adding structural connectivity. **b**, Target-wise Spearman correlations between model scores and observed CCEP probabilities across 20 limbic targets (*P* = 0.0121, two-sided signed-rank test). **c**, Fixed-model rank-correlation differences (Δ*ρ*, Distance + SC minus resting *|*FC*|*) across six cingulate and insular targets using the same symmetric-distance model as in **b**. Densities, points and horizontal bars show 400 stimulation-site bootstrap distributions and 95% percentile intervals (*n* indicates observed stimulation sites per target). **d**, Strict 10-fold out-of-sample correlations for name-aligned 68-parcel 7 T conduction delay profiles comparing tract length alone against tract length plus structural connectivity and 7 T myelin *R*_1_ (*N* = 66 cortical regions, 48 improved, two-sided *P* = 1.6 *×* 10*^−^*^6^). **e**, Lesion centrality (1 *−* 2*r/B*) and volume across 898 acute stroke patients. **f**, Volume-restricted comparison (5–40 ml, *N* = 318) split at median centrality (median NIHSS 7.0 versus 4.0, two-sided *P* = 3.9 *×* 10*^−^*^6^). **g, h**, Adjusted odds ratios per SD for NIHSS *≥* 10 (*N* = 898) and mRS *≥* 4 (*N* = 598). Densities and points show 400 patient-level bootstrap fits; diamonds and horizontal bars denote point estimates and 95% Wald intervals.

Across 20 limbic and related targets, the combined model tracked observed response probabilities more closely than absolute resting-state functional connectivity (FC) in a paired comparison of target-wise Spearman correlations (*P* = 0.0121, Figure 3b). For left area 25, the difference in rank correlation was +0.47 across 44 stimulation sites. For left area s32 it was +0.33 across 86 sites (Figure 3c). The endpoint here is the probability of an evoked intracranial response, offering a direct physiological benchmark for ranking candidate stimulation sites.

We also tested biophysical consistency with 7 T magnetic resonance imaging (MRI) estimates of cortical conduction delay ^35^ after aligning all 68 Desikan–Killiany cortical regions by name and excluding reverse-edge pairs between training and test folds in 10-fold cross-validation. Incorporating structural connectivity and 7 T myelin (*R*_1_) alongside tract length increased median held-out delay correlation from 0.795 to 0.827, improving prediction in 48 of 66 cortical regions (two-sided signed-rank *P* = 1.63 *×* 10*^−^*^6^, Figure 3d).

The anatomical model also raises a distinct question about location in the injured brain. In the Stroke Outcome Optimization Project (SOOP), we used the normalized in-plane proximity of a lesion centroid to the image center as a measure of lesion centrality.^36^ Among 318 patients with lesions of 5–40 ml, median National Institutes of Health Stroke Scale (NIHSS) scores were 7.0 for central lesions and 4.0 for peripheral lesions (two-sided *P* = 3.9 *×* 10*^−^*^6^, Figure 3e, f). Each standard deviation of centrality corresponded to adjusted odds ratios of 2.04 for NIHSS *≥* 10 in 898 patients (*P* = 1.8 *×* 10^−11^) and 1.67 for a modified Rankin Scale (mRS) score of 4–6 in 598 patients (*P* = 5.8 *×* 10*^−^*^6^, Figure 3g, h). These analyses quantify the association of lesion location with clinical severity at a given volume.

### A regional structural weight captures the balance between two spatial models

For each of 286 stimulation sites, we estimated the structural weight *α^∗^* that best described the observed response-probability profile over targets. A value of zero selects the distance kernel, and a value of one selects the long-range structural graph. Sites with higher fitted weights tended to lie further along a functional gradient from sensorimotor to association cortex (Spearman *ρ* = 0.15, Figure 4a). The distribution varied across five cytoarchitectural classes (Kruskal–Wallis *H* = 15.0, nominal *P* = 0.0047, Figure 4b). Spatial rotations gave *P*_spin_ = 0.279 for the gradient and *P*_spin_ = 0.355 for the same five-class cytoarchitectural assignment (Table S5).

**Figure 4.**
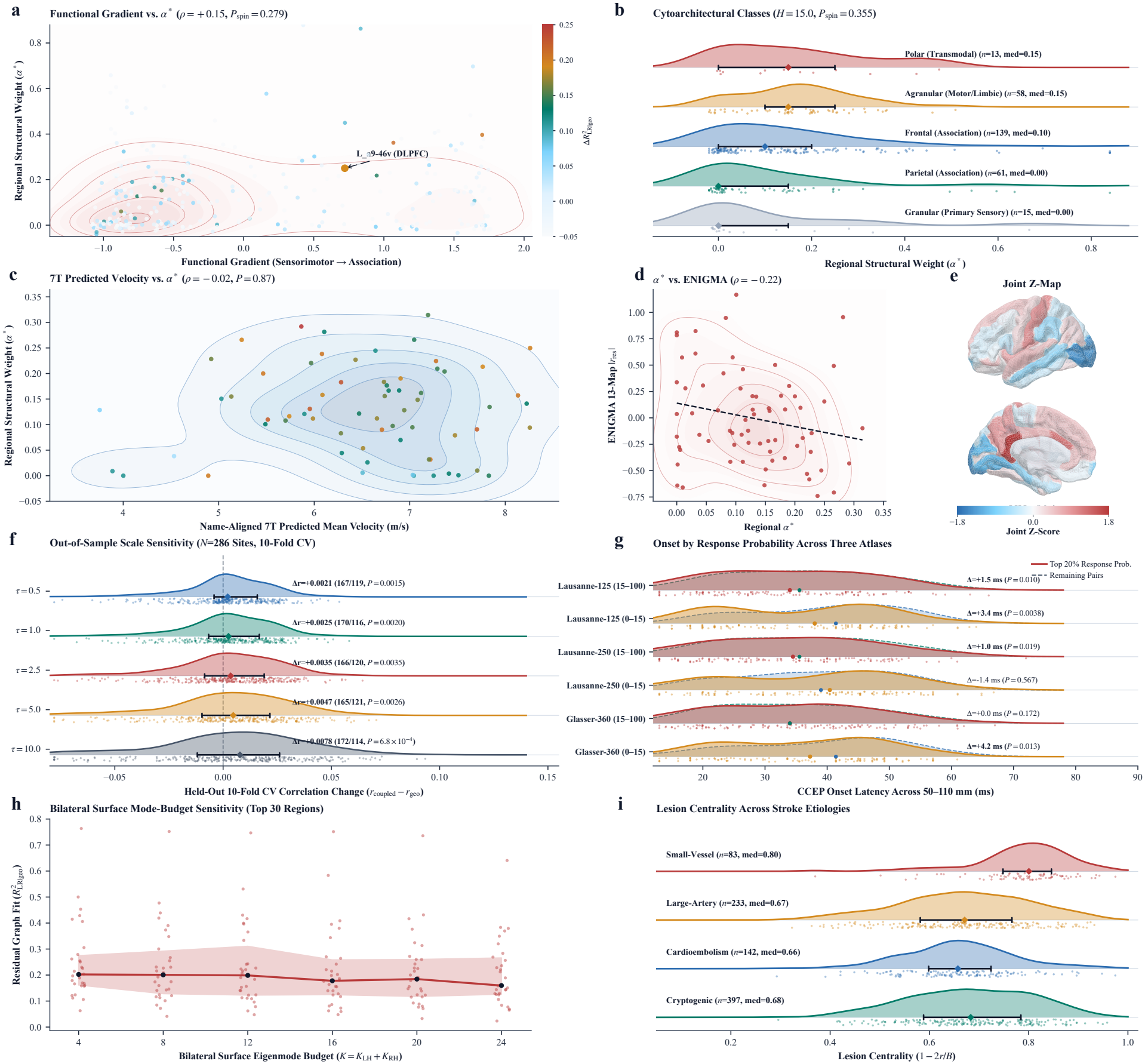
Regional coupling and out-of-sample sensitivity across anatomical scales. **a, b**, Fitted structural weight *α^∗^* by functional gradient (*ρ* = +0.15, *P*_spin_ = 0.279) and von Economo–Koskinas cytoarchitectural class (*H* = 15.0, *P*_spin_ = 0.355). **c, d**, Associations with name-aligned 7 T predicted mean velocity and ENIGMA 13-disorder residual magnitude. **e**, Mean of standardized *α^∗^* and ENIGMA residual maps. **f**, Held-out 10-fold site-grouped cross-validation correlation changes (*r*_coupled_ *− r*_geo_) across five propagation scales *τ ∈ {*0.5, 1, 2.5, 5, 10*}* (*α* selected within training folds). **g**, Onset latency stratified by the upper quintile of evoked response probability versus remaining pairs across three parcellations and two age strata (two-sided Mann–Whitney tests). **h**, Residual long-range graph fit (*R*^2^_LR|geo_) as symmetric bilateral surface eigenmode budget varies from *K* = 4 to 24 across the top 30 bilateral residual regions. **i**, Lesion centrality across stroke etiologies.

Regional structural weights showed little rank correlation with name-aligned 7 T predicted mean conduction velocity (*ρ* = *−*0.02, *P* = 0.87), and correlated at *ρ* = *−*0.22 with a regional summary of non-geometric cortical differences across 13 ENIGMA maps (Figure 4c–e). Evaluating the coupled diffusion kernel across five propagation scales (*τ* = 0.5 to 10.0) in 10-fold site-grouped cross-validation (selecting *α* strictly within training folds) yielded consistent held-out correlation improvements across all five scales (median Δ*r* = +0.0021 to +0.0078, 165–172 of 286 sites improved, two-sided *P* = 6.8 *×* 10*^−^*^4^ to 0.0035, Figure 4f).

The distance model and the parcellation also determine which spatial comparisons are possible. In the older atlas, pairs in the top quintile of response probability had median onsets 1.55 and 1.05 ms earlier in Lausanne-125 and Lausanne-250, respectively. Both groups had a median of 34 ms in Glasser-360 (Figure 4g and Table S6). This analysis groups pairs by the frequency of detected responses. Figure 1 instead defines strong pairs using independent tractography. We also varied the number of geometric modes from 4 to 24 to examine how the partition of spatial variance depends on the resolution of the surface model (Figure 4h).

### Caudate connectivity covaries with fitted regional coupling

The same structural matrix and symmetric centroid distances were aligned to both atlas age strata (Figure 5a). The younger stratum contributed 836 eligible pairs at 50–110 mm. Median onset was 35.0 ms for the 77 strongly connected pairs and 39.0 ms for the remaining 759 pairs. The adjusted contrast was *−*2.78 ms (95% CI *−*6.13 to 0.58 ms, *P* = 0.104), with a continuous slope of *−*0.82 ms per SD (*P* = 0.080, Figure 1d, h). In a pooled model across both age strata using the same symmetric centroid distances (3,984 older and 836 younger pairs), the age-stratum by connectivity interaction was *−*0.45 ms (*P* = 0.795, Figure S1f and Table S7). We therefore interpret the regional latency map as a cross-sectional contrast between sampled sites.

**Figure 5.**
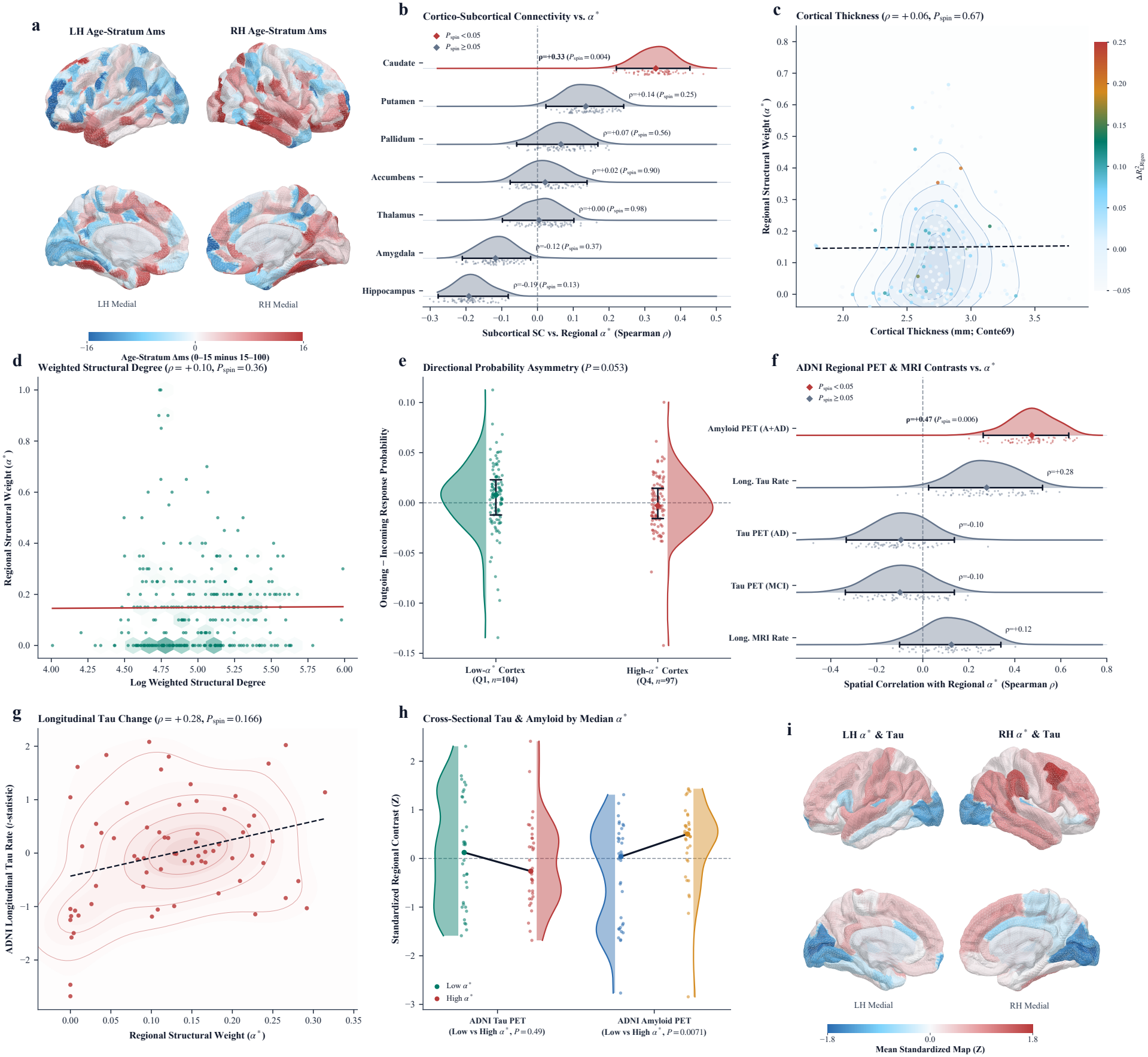
Regional response profiles, subcortical connectivity and imaging contrasts. **a**, Median outgoing latency in the younger minus the older atlas. **b**, Correlations of *α^∗^* with connectivity to seven subcortical structures. **c, d**, Cortical thickness and weighted degree. **e**, Mean outgoing minus incoming response probability at the extremes of *α^∗^*. **f**, Parcel bootstrap distributions for five Alzheimer’s Disease Neuroimaging Initiative (ADNI) maps. **g**, Regional association with longitudinal tau change. **h**, Standardized cross-sectional amyloid and tau contrasts by median *α^∗^*. **i**, Mean standardized coupling and tau-change maps. Nominal regional tests are complemented by spatial rotations in Figure S1.

Of seven subcortical structures, the caudate showed the strongest positive spatial association between its cortical structural connectivity and *α^∗^* (*ρ* = 0.331, *P*_spin_ = 0.004, Figure 5b and Figure S1a, b, d). The corresponding correlations were 0.135 for the putamen and *−*0.192 for the hippocampus. Cortical thickness and weighted structural degree gave correlations of 0.06 and 0.10, respectively (Figure 5c, d). Comparing the upper and lower quartiles of *α^∗^* for the imbalance between outgoing and incoming response probability gave nominal *P* = 0.053 (Figure 5e).

Across the Desikan–Killiany cortical parcels, the amyloid positron emission tomography (PET) contrast between amyloid-positive Alzheimer disease and amyloid-negative cognitively normal groups correlated with *α^∗^* (*ρ* = 0.474, *P*_spin_ = 0.006). The longitudinal tau-rate contrast gave *ρ* = 0.278 (*P*_spin_ = 0.166, Figure 5f–i and Figure S1b, c, e). Both the caudate and amyloid associations depended on how we summarized the stimulation data. Substituting the excess residual graph fit over rewired graphs after bilateral surface projection gave correlations of *−*0.006 and *−*0.059, respectively (Table S5).

### Individual-level consistency across acute stroke patients and TMS–EEG participants

The intracranial atlas aggregates recordings across stimulation sites; two independent participant-level cohorts allow direct assessment of individual variability. In the acute stroke cohort, lesion centrality differed across etiologies (Figure 4i) and its association with severe impairment remained consistent across age and sex strata (adjusted ORs 1.76–2.22 per SD, Figure 6a–d; compartment analyses in Figure S1g–i and Table S8).

**Figure 6.**
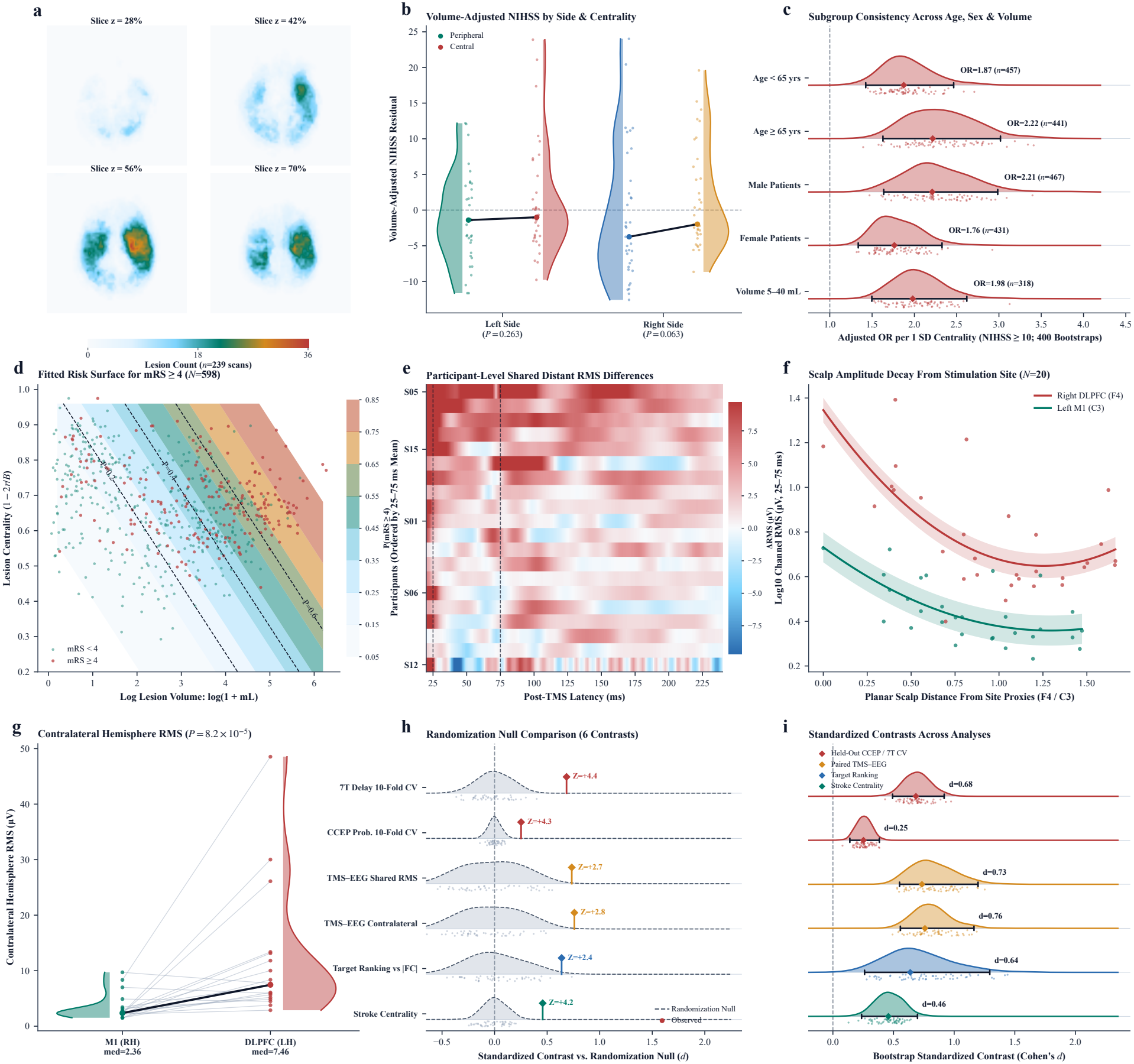
Variation across patients, participants and standardized contrasts. **a**, Lesion incidence across four relative axial slice heights (*z* = 28% to 70%) from 239 scans. **b**, Volume-adjusted NIHSS residuals by image side and median centrality. **c**, Subgroup odds ratios for NIHSS *≥* 10 adjusted for age and log volume, with 400 patient-level bootstrap distributions and 95% Wald intervals. **d**, Fitted probability of mRS *≥* 4 by lesion centrality and log volume (*N* = 598). **e**, Participant-specific instantaneous shared distant RMS differences (right DLPFC minus left M1, *µ*V) ordered by 25–75 ms mean. **f**, Log_10_ 25–75 ms channel RMS by planar scalp distance from the standard 10–20 site proxies (F4 for right DLPFC; C3 for left M1). **g**, Contralateral hemisphere RMS (left hemisphere for right DLPFC vs. right hemisphere for left M1; *N* = 20, two-sided *P* = 8.2 *×* 10*^−^*^5^). **h, i**, Randomization null distributions (500 permutations or sign flips) and 500-iteration bootstrap standardized contrasts (Cohen’s *d*) across six cross-validated, paired, or volume-restricted contrasts using the identical models as Figures 1c, 2, and 3; each row retains its own sampling unit without pooling.

In the TMS–EEG cohort, individual trajectories varied across participants while preserving robust group-level distant recruitment (Figure 6e, f). Measuring true contralateral hemisphere amplitude (left-hemisphere channels *x < −*0.15 after right DLPFC stimulation versus right-hemisphere channels *x >* 0.15 after left M1 stimulation) gave a median early RMS of 7.46 versus 2.36 *µ*V (17/20 participants, two-sided *P* = 8.2 *×* 10*^−^*^5^, Figure 6g). Figure 6h, i summarizes six held-out, paired, or volume-restricted contrasts on standardized scales against randomization nulls while retaining the distinct sampling units for each analysis.

## DISCUSSION

A cortical target responded 3.60 ms earlier on average when the source and target shared a strong structural connection, conditional on spatial separation, hemisphere, and coverage. The shortest path across a folded surface can differ markedly from the straight line through space. Accounting for both distances within hemispheres left a 3.25 ms difference. This contrast gives anatomical models a specific prediction to make about the first detectable response.

These findings connect two accounts of human cortical activity. Geometric field models relate the spatial organization of brain activity to the folded cortical surface. ^4,5^ Network models emphasize communication along interregional projections. ^9,10,28^ In our data, adding structural weight improved probability prediction for 63.7% of held-out sources. A second contribution of structural information emerged when we measured response onset in milliseconds. A shift affecting a subset of strong pairs can have a small influence on the correlation across an entire target profile. The pairwise regression quantifies this shift directly.

Axon diameter and myelination influence conduction velocity.^37–42^ Modelling studies predict that long-range projections can shape rapid evoked activity.^31^ Our observation of a 4.95 ms difference at 65–80 mm gives a quantitative target for such models. The observed onset latency reflects both conduction and the time needed to cross the detection threshold. ^25–28^ Directly controlling for evoked amplitude and rising slope preserved a 2.98–3.35 ms shift, and both peak latency (*−*3.79 ms) and modeled axonal conduction delay (*−*2.40 ms) reproduced the advantage, indicating that the timing difference extends beyond amplitude-driven threshold crossing.

The two stimulation datasets address complementary spatial scales. Intracranial stimulation provides a regional onset measure, whereas TMS–EEG provides a within-participant scalp comparison. ^32,43,44^ Using identical distant posterior electrodes far from both stimulation sites (F4 and C3) yielded higher scalp amplitudes after right prefrontal than left motor stimulation across time windows and frequency bands, reaching 20 of 20 participants at 75–150 ms and in early beta activity. Scalp measurements also reflect session-specific amplitude differences, sensory responses, muscle activity and the temporal spread of filtering. ^33,34,45,46^ The matched-electrode result therefore identifies a consistent feature of the recordings, with pathway-specific timing assessed in the intracranial atlas.

The target-ranking analysis introduces a different application of anatomical models. A clinician selecting a stimulation site may have a target in mind and several possible sites from which to reach it. For left area 25, the fixed anatomical model ranked stimulation sites more closely to the intracranial atlas than absolute resting FC did. The difference varied across targets. An experimental test would stimulate high- and low-ranked sites in the same participant and measure the response at a common target while matching stimulation intensity and separation.

A region can receive a high fitted structural weight without a large change in prediction accuracy. When the local and structural kernels yield similar spatial profiles, changing their relative weight has little effect on fit. The associations with caudate connectivity and amyloid maps describe the weight selected by the regional model. The lesion associations address impairment and relative position within the scan. Resolving the contributions of specific white-matter bundles and deep nuclei would require anatomical registration.

### Limitations of the study

The intracranial analysis links two group resources. The stimulation atlas reflects clinically selected recording locations, and its observed connections vary between age strata. The HCP weights describe typical structural connectivity across a separate cohort. The estimates therefore apply to sampled regional pairs. Testing an individual prediction would require tractography and stimulation in the same participants, with enough repeated recordings to estimate response onset at comparable signal amplitudes.

A direct test of a timing model would compare responses at equidistant targets in a single participant, with structural paths measured independently and evoked amplitudes matched. The atlas provides a quantitative benchmark for that test. Across the main distance range the adjusted shift was 3.60 ms, and the largest band estimate reached 4.95 ms.

## RESOURCE AVAILABILITY

### Lead contact

Further information and requests for resources should be directed to and will be fulfilled by the lead contact, Zekai Yu.

### Materials availability

This study did not generate new unique reagents or biological materials.

### Data and code availability

The F-TRACT atlas (version v2112) is publicly available at https://f-tract.eu/ and archived on Zenodo (https://doi.org/10.5281/zenodo.7015415). The ENIGMA Toolbox provides the HCP connectivity matrices, cortical surfaces, and parcellations. ^47^ The TMS–EEG and SOOP datasets are publicly available through OpenNeuro under accession numbers ds001849 and ds004889, respectively. Group-level 7 T conduction matrices are available as described by Asadi et al. ^35^ ADNI imaging contrasts were derived from the Alzheimer’s Disease Neuroimaging Initiative database (https://adni.loni.usc.edu/), available to approved investigators.

Tables S1–S10 report all aggregate statistical estimates and sample counts. Custom Python scripts reproducing all alignments, statistical models, cluster/patient/site bootstraps, spatial rotation tests, and figures are documented in the key resources table and are publicly available at https://github.com/YuZekai/cortical-timing-connectome.

## ACKNOWLEDGMENTS

We thank the participants and investigators of F-TRACT, the WU-Minn Human Connectome Project, the OpenNeuro TMS–EEG (ds001849) and SOOP (ds004889) studies, and the ENIGMA Consortium. Data collection and sharing for the regional amyloid, tau, and structural imaging contrasts were funded by the Alzheimer’s Disease Neuroimaging Initiative (ADNI; National Institutes of Health Grant U01 AG024904) and DOD ADNI (Department of Defense award number W81XWH-12-2-0012). ADNI is funded by the National Institute on Aging, the National Institute of Biomedical Imaging and Bioengineering, and through generous contributions from private and public partners listed at https://adni.loni.usc.edu/. The Canadian Institutes of Health Research provides funds to support ADNI clinical sites in Canada. Private sector contributions are facilitated by the Foundation for the National Institutes of Health (https://www.fnih.org). The grantee organization is the Northern California Institute for Research and Education, and the study is coordinated by the Alzheimer’s Therapeutic Research Institute at the University of Southern California. ADNI data are disseminated by the Laboratory for Neuro Imaging at the University of Southern California.

## AUTHOR CONTRIBUTIONS

Z.Y. designed the study, analyzed the data, created the figures, and prepared the manuscript.

## DECLARATION OF GENERATIVE AI AND AI-ASSISTED TECHNOLOGIES IN THE WRITING PROCESS

During the preparation of this work the authors used OpenAI GPT-6 Astra and Gemini 4 Neon to improve the readability and language quality of the manuscript. After using this tool the authors reviewed and edited the content as needed and take full responsibility for the content of the published article.

## SUPPLEMENTAL INFORMATION

Document S1 contains supplemental methods, Figure S1, and Tables S1–S10.

## STAR★METHODS

### KEY RESOURCES TABLE

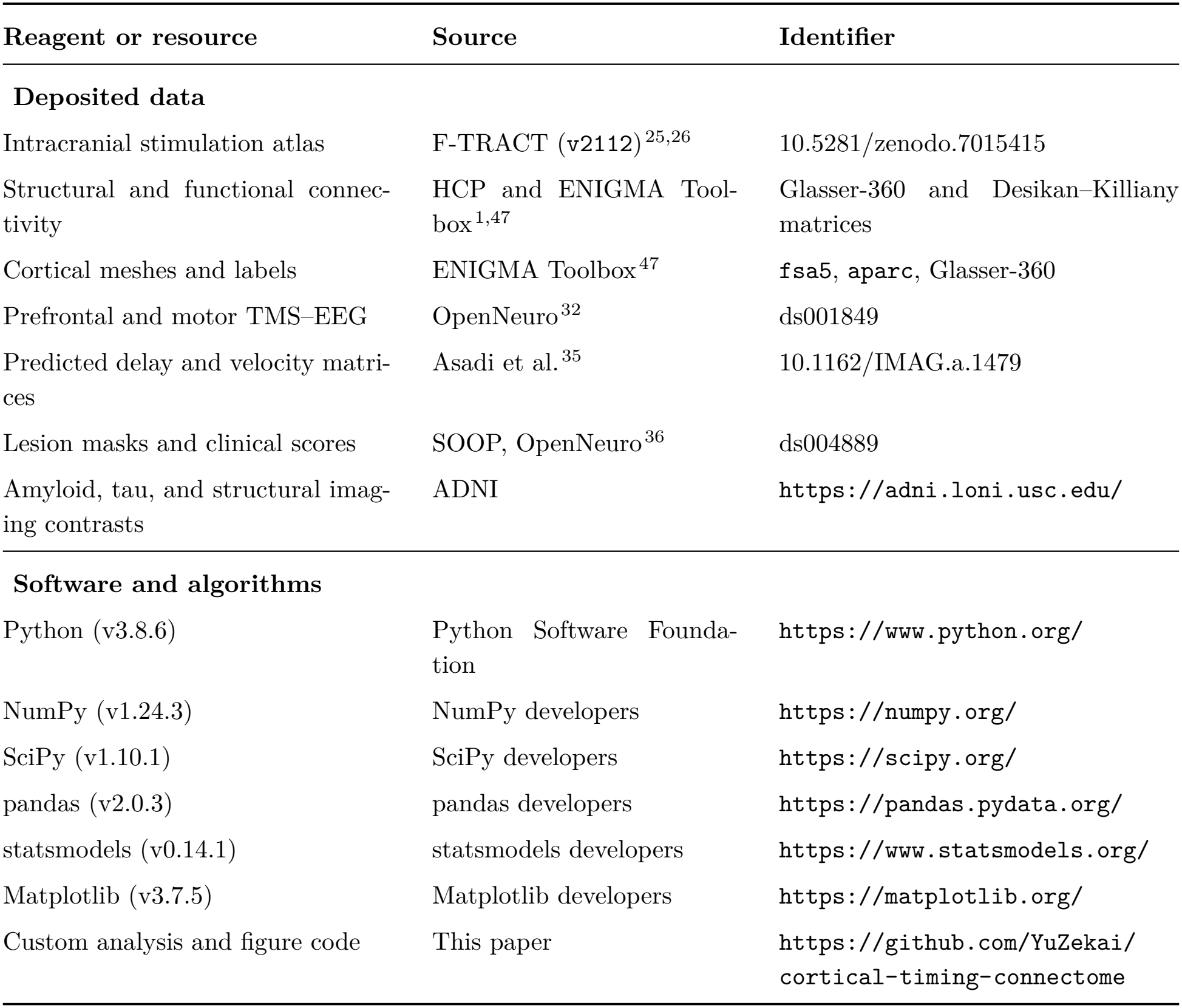

### EXPERIMENTAL MODEL AND SUBJECT DETAILS

We analyzed existing human recordings, imaging data, and group-level maps. No new participants were recruited or stimulated. The two F-TRACT strata are identified by the age labels of the atlas exports. Each observation in the primary analysis is a directed pair of regions. The number of pairs does not indicate the number of people contributing to the atlas.

The TMS–EEG comparison paired active and sham responses within each of 20 participants. The stroke analyses included 898 patients for NIHSS and 598 for mRS, according to the available outcome and covariate data. We used regional group contrasts for ADNI. Table S9 gives the number of participants contributing to each contrast. Regional analyses use parcels as the unit of observation.

### METHOD DETAILS

#### Intracranial direct electrical stimulation atlas (F-TRACT)

We obtained group-level CCEP matrices from F-TRACT^25,26^ in the Glasser-360 parcellation. ^2^ We used the `sr_8.40, seg_None_None, pl_200 and MNI-HCP-MMP1` exports for `ages_15_100 and ages_0_15`. We aligned stimulation rows and recording columns to the HCP labels. The primary analysis included directed off-diagonal pairs with onset strictly between 5 and 100 ms.

#### Structural connectivity and cortical distances

We symmetrized the HCP Glasser-360 structural matrix by averaging it with its transpose, set the diagonal to zero and transformed weights using log(1 + SC).^1,2,47^ We used two distance measures on the fsa5 surfaces (10,242 vertices per hemisphere). ^15^

1. Euclidean distance was the straight-line separation of parcel centroids.
2. Within each hemisphere, we selected the vertex in each parcel nearest to its centroid. Dijkstra’s algorithm gave the shortest path between representatives along the triangulated surface, using edge lengths in millimetres.

For each stimulation region with at least 35 observed off-diagonal targets, we fitted the probability profile with bilateral Laplace–Beltrami eigenmodes (12 nonconstant modes per hemisphere) averaged within parcels. ^4,6^ We fitted the residuals with 12 nonconstant eigenmodes of the normalized Laplacian of the structural graph beyond 50 mm. The residual *R*^2^ in Figure 1a describes variance relative to the residuals of the surface fit.

#### Non-invasive TMS–EEG cohort and sensitivity analysis

We analyzed all 20 participants in OpenNeuro ds001849.^32^ The protocol included active and sham conditions for DLPFC and M1. In 30-channel epochs spanning *−*100 to 260 ms, the preprocessing interpolated the pulse interval from *−*2 to 12 ms, subtracted the mean over *−*100 to *−*10 ms, applied a zero-phase 1–45 Hz third-order Butterworth filter and used an average reference. Epochs with absolute amplitude reaching 800 *µ*V from 25 ms onwards were excluded. The stored epochs were downsampled to 1,000 Hz. We used 7,907 retained epochs and calculated each participant’s active-minus-sham waveform separately for each stimulation site.

We defined electrode distances in normalized 10–20 planar coordinates from standard scalp site proxies matching the hemispheres targeted by Freedberg et al. ^32^ (neuronavigated right DLPFC approximated by F4; motor-hotspot left M1 approximated by C3). To ensure an identical spatial mask across conditions, we selected the seven common distant electrodes with planar distance *d >* 0.85 from both F4 and C3 (P4, O1, O2, P8, IZ, CP6 and TP10) and computed RMS amplitude across those channels and time points. Contralateral hemisphere RMS evaluated left-hemisphere channels (*x < −*0.15) for right DLPFC stimulation and right-hemisphere channels (*x >* 0.15) for left M1 stimulation. For band comparisons we filtered the full active-minus-sham difference waveform in each band before measuring shared distant RMS over 25–75 ms. All paired Wilcoxon signed-rank tests were two-sided and nominal.

#### Regional profiles, target ranking, and 7 T consistency

To model the probability profile from each source we constructed a local weight matrix with entries exp[-*D_ij_*^2^/(2*σ*^2^)], where *D_ij_* is centroid distance and *σ* = 18 mm. A second matrix contained log-transformed structural weights beyond 50 mm. We set the diagonals to zero and computed the symmetric normalized Laplacians *L_G_* and *L_W_*. For a unit input at source *s*, column *s* of

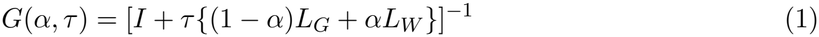

gives the model profile. To map regional structural coupling *α^∗^*, we maximized Pearson correlation with observed off-diagonal probabilities over 21 equally spaced values of *α* from 0 to 1 at *τ* = 2.5 across sites with at least 40 observed targets. To evaluate scale sensitivity without in-sample selection bias (*τ ∈ {*0.5, 1, 2.5, 5, 10*}*, Figure 4f), we performed 10-fold site-grouped cross-validation, selecting *α ∈ {*0.05, 0.10, 0.15, 0.20, 0.30, 0.50*}* strictly on the training folds and testing *r*_coupled_*−r*_geo_ on held-out sites via two-sided signed-rank tests.

For target-wise ranking, we fixed *α* = 0.30 and correlated model scores with response probabilities across at least 25 observed stimulation sites per target. We compared Spearman correlations for the fixed model and absolute resting FC with a paired two-sided signed-rank test. For the cingulate map we averaged scores over left 25, s32, a24 and a32pr and standardized over sites before subtraction. Uncertainty distributions for the six target contrasts in Figure 3c were obtained from 400 non-parametric bootstrap resamples of the observed stimulation sites per target.

For the 7 T biophysical consistency analysis, we mapped the 68 cortical rows (`ctx-lh-*` and `ctx-rh-*`) from the 83-region 7 T tract-length (`connmat_length.csv`) and longitudinal relaxation rate *R*_1_ (`connmat_myelin_r1.csv`) matrices to the 68-region HCP Desikan–Killiany structural connectome by exact region name. ^35^ Across 66 cortical regions with at least 10 positive finite off-diagonal predicted delays, we performed 10-fold cross-validation excluding all reverse-edge pairs (*j, i*) whenever either endpoint belonged to the test fold, comparing linear regression on tract length alone against tract length plus log(1 + SC) and 7 T myelin *R*_1_ (Figure 3d). Regional mean predicted velocity in Figure 4c was likewise aligned by exact parcel name across all 68 cortical regions.

#### Atlas comparisons and regional maps

We grouped pairs by the upper quintile of response probability within each parcellation and age stratum, including ties. We retained finite probabilities, atlas distances strictly between 50 and 110 mm and latencies strictly between 5 and 120 ms, comparing onset distributions with two-sided Mann–Whitney tests. For the regional age map we subtracted the median outgoing latency in the older stratum from the younger median. Table S7 details the pooled interaction model on symmetric centroid distances.

We obtained the functional gradient from the leading nonconstant eigenvector of normalized cosine affinities between functional profiles after retaining the upper decile of each row. The gradient sign was fixed by assigning a negative value to the first cortical parcel (L_V1). We classified each parcel by the modal von Economo–Koskinas label among classes 1–5. For the bilateral mode-budget analysis (Figure 4h), we selected the top 30 sources ranked by bilateral excess residual graph fit (Δ*R*^2^_LR|geo_) and varied the symmetric surface mode budget *K ∈ {*4, 8, 12, 16, 20, 24*}* equally across left and right hemispheres (*K/*2 modes per hemisphere).

We averaged left and right subcortical connectivity for each structure before log transformation. We calculated outgoing minus incoming mean response probability for each region and compared the upper and lower quartiles of *α^∗^* using a two-sided Mann–Whitney test. To align maps across atlases, we assigned regional values to surface vertices and averaged available values within each Desikan–Killiany parcel. The ENIGMA summary averaged absolute residuals after geometric projection across 13 cortical maps. ^47^

We used standardized regional group contrasts from the Alzheimer’s Disease Neuroimaging Initiative (ADNI). Cross-sectional contrasts used age- and sex-adjusted PET measures for amyloid-positive Alzheimer disease or mild cognitive impairment and amyloid-negative cognitively normal controls. Longitudinal maps compared tau change by amyloid status and MRI change by diagnosis. Table S9 lists the contributing samples. For maps of joint spatial variation we averaged the two standardized regional values. We used 400 parcel bootstrap draws for descriptive distributions and 1,000 rotations of centered unit-length parcel centroids for spatial inference. The two hemispheres used reflected rotations and nearest-neighbor assignment. We calculated two-sided rotation probabilities by adding one to the exceedance count and denominator. We report nominal tests across maps.

#### Stroke imaging and clinical phenotypes

We analyzed SOOP lesion masks with at least three positive voxels. ^36^ We multiplied voxel counts by voxel volume to obtain lesion volume *V* in millilitres. For the in-plane distance *r* between the lesion centroid and image center and the smaller in-plane field of view *B*, we defined centrality as 1 *−* 2*r/B*, clipped to [0, 1]. This image coordinate approximates lesion position without tract segmentation. We quantified vertical extent by the axial span in millimetres. Clinical analyses included patients with the outcome and model variables available for that analysis.

We fitted logistic regressions for NIHSS *≥* 10 and mRS *≥* 4 using standardized log(1 + *V*), centrality, vertical extent, age and sex. We calculated Wald intervals on the log-odds scale and obtained empirical uncertainty densities via 400 non-parametric patient-level bootstrap resamples (Figure 3g, h and Figure 6c). The volume-restricted analysis compared NIHSS above or at versus below median centrality within 5–40 ml using a two-sided Mann–Whitney test. Separate subgroup models used standardized log volume, age and centrality. The mRS surface used log volume and centrality. For incidence maps we sampled masks at regular file intervals and rescaled three-slice maximum projections to 64 *×* 64 pixels at four relative heights. Image side was defined by the first centroid coordinate. We compared residuals from a linear fit of NIHSS to log volume within each side. Table S8 gives the definitions of the spatial compartments.

### QUANTIFICATION AND STATISTICAL ANALYSIS

The primary estimand was the adjusted mean difference in onset between strong and reference pairs at 50–110 mm in the older atlas. A negative coefficient denotes earlier onset for strong pairs. Results and legends identify each sampling unit. The additional threshold, distance-band, age, regional, and subgroup analyses describe sensitivity and heterogeneity.

#### Two-way cluster-robust regression and cluster bootstrapping

We estimated latency differences by ordinary least squares, clustering on stimulation region (*g*_1_) and recording region (*g*_2_).^48^ We used the two-way covariance estimator

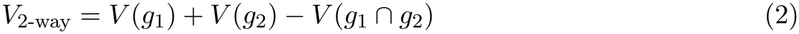

with finite-cluster corrections. The primary (50–110 mm) and broad (30–130 mm) models included linear and quadratic Euclidean distance, an interhemispheric indicator and standardized counts of finite latencies in each source row and target column. Strong connections were those at or above the 60th percentile of positive weights for unique pairs beyond 50 mm. Sensitivity analyses varied the threshold from the 50th to the 90th percentile. Continuous models standardized log weights within each analysis sample. Within-hemisphere models included surface distance, coverage and linear Euclidean distance, with the quadratic term added in the bilateral and hemisphere-specific fits of Figure 1i. We report pointwise 95% intervals and two-sided normal-reference tests. Threshold and band analyses are exploratory.

We resampled entire stimulation regions with replacement 300 times per specification and retained all their constituent pairs. The distributions in Figure 1d–f, h, i depict the resulting coefficients. Inference uses the two-way covariance above.

#### Site-grouped cross-validation

We evaluated all finite off-diagonal entries for sources with at least 25 observed targets using ten source-grouped folds and split-hemisphere cross-validation. Held-out sources could occur as targets during training. The signed distance predictor used negative Euclidean distance for probability and positive distance for latency. Distance ridge included *D*_euc_ and exp(*−D*_euc_*/λ*). Distance plus SC added log(1 + SC). We chose the decay length from 15, 25, 40, 60 and 90 mm by median training-source correlation, standardized predictors on training entries and fitted ridge regression with penalty 10. We compared paired held-out Pearson correlations using two-sided Wilcoxon signed-rank tests.

#### Standardized comparisons

We divided the mean paired difference by its sample SD for held-out 10-fold CV correlations (7 T delay *N* = 66 from Figure 3d and CCEP response probability *N* = 317 using the identical 10-fold cross-validation splits and predictors as Figure 1c), paired TMS–EEG amplitudes (*N* = 20, shared-electrode distant RMS and contralateral hemisphere RMS), and target-wise rank correlations (*N* = 20 from Figure 3b). For the two independent volume-restricted stroke groups (*N* = 318) we used the pooled within-group SD. Uncertainty and null distributions in Figure 6h, i were obtained from 500 non-parametric bootstrap resamples and 500 sign flips of paired differences or permutations of group labels.

