## Supplemental Information for "Strong long-range connections mark earlier cortical responses beyond surface geometry in humans"

School of Computer Science and Technology, Hangzhou Dianzi University, Hangzhou, Zhejiang Province 310018, PR China.
Correspondence: yuzekai@hdu.edu.cn


---

#### Supplemental information

##### Contents



| Item | Topic | Page |
| --- | --- | ---: |
| Supplemental methods | Definitions and statistical comparisons | 2 |
| Figure S1 | Spatial, age and lesion analyses | 3 |
| Table S1 | Onset latency by distance band | 4 |
| Table S2 | Sensitivity to the structural threshold | 4 |
| Table S3 | Prediction at held-out stimulation sites | 4 |
| Table S4 | Paired scalp responses to stimulation | 5 |
| Table S5 | Spatial associations under cortical rotations | 5 |
| Table S6 | Onset latency by response probability | 6 |
| Table S7 | Age stratum and structural connectivity | 7 |
| Table S8 | Lesion position and clinical outcomes | 7 |
| Table S9 | Samples for regional imaging contrasts | 7 |
| Table S10 | Amplitude, peak-latency, axonal-delay and matched controls | 8 |

### Supplemental methods

#### Structural connectivity and evoked response probability

The structural analysis in Figure 1 classifies pairs using independent tractography. We defined each threshold from positive structural weights for unique pairs separated by more than 50 mm. The reference group includes all remaining pairs, including those with zero weight. Tables S1 and S2 report how the onset contrast varies with distance and the threshold.

The three-atlas comparison in Figure 4g uses the fraction of stimulations that elicited a response. For each atlas and age stratum, we retained pairs with finite response probabilities, atlas distances strictly between 50 and 110 mm and onsets strictly between 5 and 120 ms. The high-probability group includes pairs at or above the 80th percentile, retaining ties. This definition allows comparisons across parcellations without transferring structural weights between them. Age strata describe separate atlas samples (Table S6).

#### Regional maps and age strata

For each site, $\alpha^*$ denotes the structural weight that maximized the correlation between modeled and observed response probabilities. To assess spatial correspondence, we compared each observed correlation with those from 1,000 rotations of parcel centroids. Table S5 also reports the corresponding associations for the excess residual graph fit over rewired graphs.

For each age stratum we subtracted the median latency of strong pairs from the median of reference pairs. We then subtracted the younger contrast from the older contrast. The bootstrap distribution in Figure S1f describes this difference in medians. The regression in Table S7 tests the interaction on the mean latency scale.

#### Lesion compartments

For voxel coordinates $(i, j, k)$ on an $n_x \times n_y \times n_z$ grid we defined

$$r = \sqrt{[(i/n_x - 0.5)/0.35]^2 + [(j/n_y - 0.5)/0.42]^2}, \qquad z = k/(n_z - 1).$$

The superior central fraction includes lesion voxels with $0.52 \leq z \leq 0.78$ and $0.15 \leq r \leq 0.72$. The lower central fraction uses $0.34 \leq z < 0.52$ and $r \leq 0.55$. The peripheral fraction uses $r > 0.72$ or $z > 0.78$. These masks leave some voxels unclassified. The fractions measure position in the image grid (Table S8). Identifying individual tracts would require anatomical registration.

#### Empirical resampling in the figures

Uncertainty densities in the main and supplemental figures derive from empirical non-parametric resampling: Figure 1d–f, h, i uses 300 stimulation-region cluster bootstrap resamples per specification (paired with exact two-way cluster-robust 95% confidence intervals); Figure 3c uses 400 stimulation-site bootstrap resamples per target; Figure 3g, h and Figure 6c use 400 patient-level bootstrap resamples (paired with 95% Wald intervals); Figure 5b, f uses 400 cortical-parcel bootstrap resamples (paired with 1,000 spherical spatial rotations for $P_{\text{spin}}$); Figure 6h, i uses 500 sign-flip/permutation randomizations and 500 bootstrap resamples across six contrasts matching Figures 1c, 2, and 3; and Figure S1g–i uses 300 patient-level bootstrap resamples.

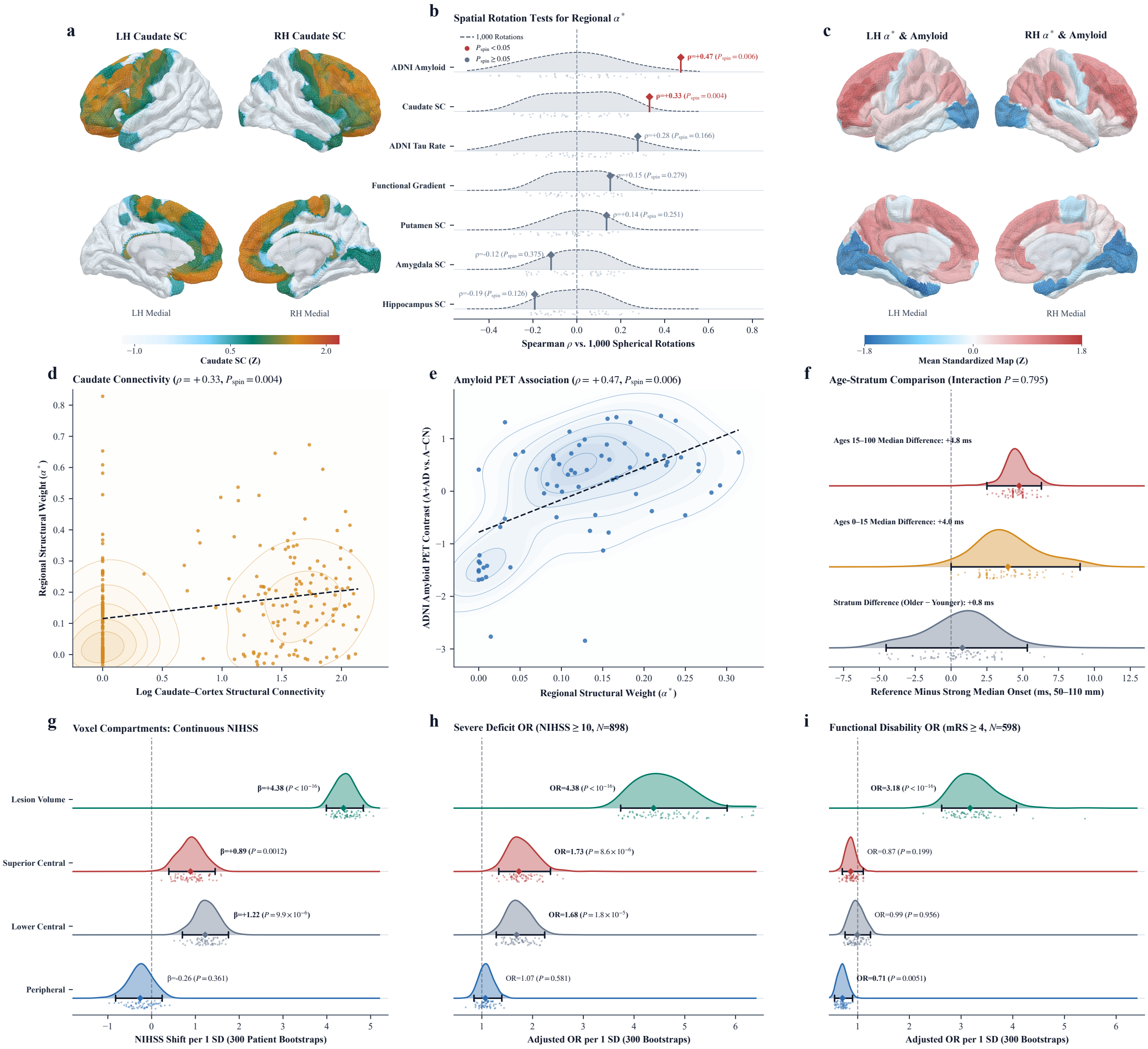


**Figure S1. Spatial rotations, age strata, and lesion compartments, related to Figures 3–6.** **a**, Cortical structural connectivity to the caudate. **b**, Spatial correlations with $\alpha^*$ evaluated against 1,000 spherical cortical rotations ($P_{\text{spin}}$). **c**, Mean of standardized ADNI amyloid PET and regional $\alpha^*$ maps. **d, e**, Regional associations of $\alpha^*$ with caudate connectivity ($\rho = +0.33$, $P_{\text{spin}} = 0.004$) and amyloid PET burden ($\rho = +0.47$, $P_{\text{spin}} = 0.006$). **f**, Differences in median onset between reference and strong pairs (50–110 mm, symmetric centroid distance) within ages 15–100 (+4.8 ms) and ages 0–15 (+4.0 ms), and the older-minus-younger difference (+0.8 ms; pooled linear interaction $P = 0.795$, Table S7). **g–i**, Linear and logistic multivariable coefficients for lesion voxel compartments defined by normalized image coordinates (300 patient bootstrap resamples and 95% percentile intervals).

**Table S1. Distance-band estimates in the atlas for ages 15–100.**

| Band (mm) | Pairs | Strong | Shift (ms) | $P$ | Slope (ms/SD) | $P$ |
|---|---:|---:|---:|---:|---:|---:|
| 35–50 | 4,759 | 386 | −1.45 | 0.0223 | −0.09 | 0.609 |
| 50–65 | 2,507 | 156 | −2.93 | 0.0036 | −0.66 | 0.0107 |
| 65–80 | 1,015 | 54 | −4.95 | 0.0037 | −1.55 | $4.41 \times 10^{-5}$ |
| 80–110 | 462 | 20 | −1.47 | 0.635 | +0.15 | 0.826 |

SD, standard deviation. Pair counts, binary shifts and continuous slopes refer to the Euclidean models. Connectivity is standardized within each band. In the separate within-hemisphere analysis of 65–80 mm pairs, adding surface distance gave a slope of $-1.62$ ms per SD ($P = 1.3 \times 10^{-4}$, Figure 1h).

**Table S2. Structural threshold sensitivity at 50–110 mm (ages 15–100).**

| Upper fraction | Strong pairs | Shift (ms) | 95% CI (ms) | $P$ |
|---|---:|---:|---:|---:|
| 50% | 283 | −3.44 | [−4.96, −1.92] | $8.87 \times 10^{-6}$ |
| 40% | 230 | −3.60 | [−5.25, −1.95] | $1.86 \times 10^{-5}$ |
| 30% | 179 | −4.16 | [−6.19, −2.13] | $5.82 \times 10^{-5}$ |
| 20% | 108 | −4.25 | [−6.82, −1.67] | 0.00124 |
| 10% | 69 | −3.92 | [−7.08, −0.76] | 0.0151 |

CI, confidence interval. Shifts indicate strong minus reference onset. Intervals and tests use covariance clustered by stimulated region and recording region. The 40% row is the main specification.

**Table S3. Correlations for the models shown in Figure 1c.**

| Comparison | Sites | Distance | Ridge | Ridge + SC | W/L | $P$ |
|---|---:|---:|---:|---:|---:|---:|
| *Response probability* | | | | | | |
| Left to right | 162 | 0.3883 | 0.3865 | 0.3829 | 95/67 | 0.0395 |
| Right to left | 155 | 0.3449 | 0.3442 | 0.3478 | 106/49 | $1.91 \times 10^{-7}$ |
| 10-fold CV | 317 | 0.3742 | 0.3731 | 0.3734 | 202/115 | $3.19 \times 10^{-7}$ |
| *Onset latency* | | | | | | |
| Left to right | 141 | 0.3939 | 0.4082 | 0.4056 | 79/62 | 0.727 |
| Right to left | 132 | 0.3257 | 0.3643 | 0.3607 | 59/73 | 0.693 |
| 10-fold CV | 273 | 0.3635 | 0.3872 | 0.3885 | 138/135 | 0.609 |

Correlations are medians across test sources. CV, cross-validation. Distance uses the negative sign for probability and the positive sign for latency. The last two columns compare paired correlations with and without structural connectivity (SC). W/L gives counts of positive and negative changes. The Wilcoxon signed-rank tests use the complete paired differences. Separate group medians can differ in direction from the majority of paired changes.

**Table S4. Paired TMS–EEG comparisons in 20 participants (right DLPFC F4 vs. left M1 C3).**

| TMS–EEG measure (RMS in $\mu$V; ratio dimensionless) | DLPFC (F4) | M1 (C3) | Count (of 20) | $P$ |
| --- | ---: | ---: | ---: | ---: |
| Shared distant RMS, 25–75 ms (7 ch) | 5.62 | 2.38 | 17/20 | $8.2 \times 10^{-5}$ |
| Shared distant RMS, 75–150 ms (7 ch) | 5.41 | 2.06 | 20/20 | $1.91 \times 10^{-6}$ |
| Shared distant RMS, 150–240 ms (7 ch) | 3.33 | 1.80 | 18/20 | $1.34 \times 10^{-4}$ |
| Contralateral hemisphere RMS, 25–75 ms | 7.46 | 2.36 | 17/20 | $8.2 \times 10^{-5}$ |
| Shared distant theta (4–7 Hz, 25–75 ms) | 1.57 | 0.47 | 18/20 | $1.9 \times 10^{-5}$ |
| Shared distant alpha (8–12 Hz, 25–75 ms) | 2.36 | 0.71 | 18/20 | $4.8 \times 10^{-5}$ |
| Shared distant beta (13–30 Hz, 25–75 ms) | 3.90 | 1.14 | 20/20 | $1.91 \times 10^{-6}$ |
| Shared distant gamma (30–45 Hz, 25–75 ms) | 1.52 | 0.36 | 19/20 | $5.7 \times 10^{-6}$ |
| Shared distant/local ratio (25–75 ms) | 0.32 | 0.52 | 4/20 | 0.0056 |

Values are medians across 20 participants for active-minus-sham waveforms following right DLPFC (F4) and left M1 (C3) stimulation in OpenNeuro `ds001849`. The seven shared distant electrodes ($d > 0.85$ from both F4 and C3) are P4, O1, O2, P8, IZ, CP6 and TP10. Contralateral hemisphere RMS uses left-hemisphere channels ($x < -0.15$) for right DLPFC and right-hemisphere channels ($x > 0.15$) for left M1. The final row reports shared distant RMS normalized by local RMS ($d < 0.65$ from each site proxy), reflecting stronger near-coil prefrontal amplitude under F4. Count gives participants with higher values after DLPFC stimulation. Tests are two-sided Wilcoxon signed-rank tests (nominal).

**Table S5. Regional associations under spatial rotations.**

| Regional measure | $\rho(\alpha^*)$ | $P_{\text{spin}}$ | $\rho(\Delta R^2)$ | $P_{\text{spin}}$ |
| --- | ---: | ---: | ---: | ---: |
| Caudate connectivity | 0.331 | 0.004 | −0.006 | 0.944 |
| Putamen connectivity | 0.135 | 0.251 | 0.063 | 0.541 |
| Hippocampal connectivity | −0.192 | 0.126 | 0.073 | 0.387 |
| Amygdala connectivity | −0.117 | 0.375 | — | — |
| Functional gradient | 0.152 | 0.279 | — | — |
| Weighted degree | 0.104 | 0.361 | — | — |
| Cortical thickness | 0.058 | 0.665 | — | — |
| Amyloid PET | 0.474 | 0.006 | −0.059 | 0.666 |
| Longitudinal tau change | 0.278 | 0.166 | −0.091 | 0.538 |

The fitted weight $\alpha^*$ maximizes the within-source profile correlation. $\Delta R^2$ denotes the excess residual fit of the long-range graph relative to 30 degree-preserving rewired graphs after projecting out 12 surface modes per hemisphere. Dashes denote unreported tests. Rotation probabilities are nominal. The spatial test of cytoarchitectural class restricted vertex labels to von Economo–Koskinas classes 1–5 before taking the parcel mode, matching Figure 4b ($H = 15.01$, nominal $P = 0.0047$, $P_{\text{spin}} = 0.355$).

**Table S6. Onset by response probability across three atlases (Figure 4g).**

| Atlas | Ages | $n_{\mathrm{H}}$ | $n_{\mathrm{L}}$ | H (ms) | L (ms) | $\Delta$ (ms) | Two-sided $P$ |
| --- | --- | ---: | ---: | ---: | ---: | ---: | ---: |
| Lausanne-125 | 15–100 | 508 | 1,558 | 34.00 | 35.55 | +1.55 | 0.0104 |
| Lausanne-125 | 0–15 | 120 | 342 | 38.00 | 41.41 | +3.41 | 0.0038 |
| Lausanne-250 | 15–100 | 956 | 1,011 | 34.50 | 35.55 | +1.05 | 0.0190 |
| Lausanne-250 | 0–15 | 173 | 148 | 40.43 | 39.00 | −1.43 | 0.5670 |
| Glasser-360 | 15–100 | 757 | 1,415 | 34.00 | 34.00 | 0.00 | 0.1716 |
| Glasser-360 | 0–15 | 168 | 201 | 37.25 | 41.41 | +4.16 | 0.0130 |

H and L denote the top-20% response-probability group and remaining pairs across 50–110 mm. Values are median onset times; positive $\Delta$ indicates earlier median onset in H. Tests are two-sided Mann–Whitney rank-sum tests matching Figure 4g.

**Table S7. Pooled age-stratum interaction model for onset latency (Figure S1f).**

| Term | Estimate (ms) | SE | Two-sided $P$ |
| --- | ---: | ---: | ---: |
| Younger reference at 70 mm | 37.62 | 0.47 | $< 10^{-16}$ |
| Older stratum (ages 15–100 vs. 0–15) | −3.38 | 0.50 | $1.22 \times 10^{-11}$ |
| Strong structural connection (top 40%) | −3.07 | 1.49 | 0.0399 |
| Older stratum × strong connection | −0.45 | 1.72 | 0.795 |
| Euclidean distance (per mm) | +0.028 | 0.015 | 0.0709 |

SE, standard error. Pooled ordinary least-squares model across all 3,984 older-stratum and 836 younger-stratum directed pairs separated by 50–110 mm using symmetric `fsa5` centroid Euclidean distances and the shared HCP top-40% long-range structural threshold (matching Figure 1). Non-parametric difference between median contrasts (+4.8 ms in ages 15–100 versus +4.0 ms in ages 0–15) is +0.8 ms (Figure S1f).

**Table S8. Associations of lesion compartments with NIHSS and mRS.**

| Predictor | NIHSS $\beta$ | OR (NIHSS $\geq 10$) | OR (mRS $\geq 4$) |
| --- | ---: | ---: | ---: |
| Log lesion volume | 4.38 | 4.38 | 3.18 |
| Superior central fraction | 0.89 | 1.73 | 0.87 |
| Lower central fraction | 1.22 | 1.68 | 0.99 |
| Peripheral fraction | −0.26 | 1.07 | 0.71 |
| Age | 0.44 | 1.07 | 1.71 |
| Male sex | −0.24 | 0.79 | 1.12 |

NIHSS, National Institutes of Health Stroke Scale. mRS, modified Rankin Scale. OR, odds ratio. Models include all six predictors. Continuous predictors were standardized. NIHSS models include 898 patients and the mRS model includes 598.

**Table S9. Samples contributing to the five regional ADNI contrasts in Figure 5f.**

| Map | Groups | Group 1 | Group 2 |
| --- | --- | ---: | ---: |
| Amyloid PET | A+ AD vs A− CN | 235 | 646 |
| Tau PET | A+ AD vs A− CN | 110 | 524 |
| Tau PET | A+ MCI vs A− CN | 225 | 524 |
| Longitudinal tau rate | A+ vs A− | 278 | 235 |
| Longitudinal MRI rate | AD vs CN | 484 | 604 |

ADNI, Alzheimer's Disease Neuroimaging Initiative. PET, positron emission tomography. MRI, magnetic resonance imaging. A+ and A− indicate amyloid positivity and negativity. AD, Alzheimer disease. CN, cognitively normal. MCI, mild cognitive impairment. Participants may contribute to multiple contrasts. Each spatial correlation uses available parcels in the 68-region atlas.

**Table S10. Amplitude, peak-latency, axonal-delay and 1:1 distance-matched controls (50–110 mm).**

| Endpoint | Model / matching specification | $N$ | Strong | Shift (ms) | Two-sided $P$ |
| --- | --- | --- | --- | --- | --- |
| Onset latency | Primary (baseline) | 3,984 | 230 | $-3.60$ | $1.86 \times 10^{-5}$ |
| Onset latency | Primary + amplitude (linear) | 3,984 | 230 | $-3.46$ | $4.08 \times 10^{-5}$ |
| Onset latency | Primary + log(amplitude) | 3,984 | 230 | $-3.35$ | $6.28 \times 10^{-5}$ |
| Onset latency | Primary + log(amplitude) + slope | 3,984 | 230 | $-2.98$ | $1.57 \times 10^{-4}$ |
| Onset latency | Primary + log(amplitude) + prob. | 3,984 | 230 | $-3.53$ | $1.63 \times 10^{-5}$ |
| Onset latency | Dual geometry + log(amplitude) | 3,622 | 195 | $-2.68$ | $2.07 \times 10^{-3}$ |
| Onset (65–80 mm) | Band 65–80 mm + log(amplitude) | 1,015 | 54 | $-4.91$ | $4.15 \times 10^{-3}$ |
| Peak latency | Primary | 3,984 | 230 | $-3.79$ | $8.09 \times 10^{-5}$ |
| Peak latency | Primary + log(amplitude) | 3,984 | 230 | $-3.74$ | $1.08 \times 10^{-4}$ |
| Peak latency | Dual geometry | 3,622 | 195 | $-3.19$ | $2.09 \times 10^{-3}$ |
| Peak latency | Dual geometry + log(amplitude) | 3,622 | 195 | $-3.01$ | $3.56 \times 10^{-3}$ |
| Axonal delay | Primary | 3,984 | 230 | $-2.40$ | $2.66 \times 10^{-4}$ |
| Axonal delay | Dual geometry | 3,622 | 195 | $-1.86$ | $3.64 \times 10^{-3}$ |
| Onset (1:1 matched) | Euclidean matched (med $\lvert\Delta D\rvert = 0.007$ mm) | 460 | 230 | $-3.29$ | $2.69 \times 10^{-3}$ |
| Onset (1:1 matched) | Dual-geometry matched (intra-hemi) | 390 | 195 | $-2.81$ | $5.53 \times 10^{-3}$ |

Regression rows report two-way cluster-robust estimates and two-sided $P$ values (clustered by stimulation and recording region) using the F-TRACT `ages_15_100` Glasser-360 exports (`onset_latency`, `peak_latency`, `axonal_conduction_delay`, `amplitude`, `slope`, `probability`). Dual geometry adjusts simultaneously for Euclidean distance, quadratic Euclidean distance, cortical surface geodesic distance and sampling coverage within hemispheres. Matched rows report mean paired difference and two-sided Wilcoxon signed-rank $P$ values from optimal 1:1 assignment without replacement (Euclidean-matched medians: 29.25 vs. 33.67 ms; dual-geometry-matched medians: 29.69 vs. 33.59 ms).
